# PrePAIReD: Preprocessing of Proteomic data sets to obtain robust and AI-Ready Data

**DOI:** 10.64898/2026.11.27.769732

**Authors:** Oliver Lemke, Boris Martin Zühlke, Nooshin Omranian, Dominik Bierbaum, Clemens Dierks, Álvaro Gómez-Pérez, Luise C. Nagel, Shaon Basu, Roza Sürme Mizrak, Vadim Farztdinov, Orr Shomroni, Kai Beckschulte, Michael Mülleder, Markus Ralser

## Abstract

Mass spectrometry-based proteomics is increasingly used to analyse large-scale, systematically designed experiments and cohort studies, generating data sets that serve as training resources for advanced computational and artificial intelligence models. However, native proteomic data sets contain inherent technical structure resulting from batch effects, stochastic elements, and changes in instrument performance, which must be addressed to ensure reliable, reproducible downstream analyses. However, preprocessing of proteomic data sets to remove these effects can be highly time-consuming, requires expert knowledge, and currently lacks community-wide applied standards. As a consequence, proteomic data sets are often difficult to reproduce from the underlying raw data. At the same time, for many data sets there is the potential for further improvements by applying advanced preprocessing strategies.

To address these needs, we developed PrePAIReD, a versatile, modular and reproducible preprocessing suite to bridge the gap between search engine-based raw data processing and downstream biological analysis. PrePAIReD is designed to offer a high degree of flexibility while maintaining user-friendliness, providing on-the-fly evaluation and full data provenance. The pipeline incorporates 44 established and novel methods across six processing modules for preprocessing steps like imputation, batch correction and summarisation. To maximise accessibility, PrePAIReD provides a Docker environment, a graphical user interface, a Nextflow workflow, ready-to-use default settings and extensive documentation. As a proof of concept, we applied PrePAIReD to plasma proteomic data sets generated for COVID-19 in patients and drug-exposed cell lines, demonstrating the successful removal of technical artefacts while preserving biological signals. PrePAIReD is open-source software distributed under the MIT license and available at https://github.com/Ralser-lab/PrePAIReD.

## 1. Introduction

Large-scale experimental and cohort studies are increasingly important in biology and medicine, and bottom-up mass spectrometry (MS) has emerged as a technology of choice for their proteomic characterisation^1,2^. Advances in data acquisition strategies and measurement throughput now enable the quantification of tens of thousands of precursors per sample across hundreds to thousands of samples^3–8^. These technological advances are transforming proteomics from predominantly static measurements towards dynamic and systematic investigations of biological processes, including sampled time series ^9^, the exploration of naturally occurring genetic variation^10^, and functional studies involving genetic knockouts and other cellular perturbations^7^. By facilitating quantitative comparisons across diverse experimental conditions, proteomics can reveal complex biological responses and functional relationships. For instance, an early successful application of machine learning to systematically generated proteomic data demonstrated that the metabolome could be predicted from the proteome, while generating hypotheses about the causal role of specific proteomic changes^11^. Moreover, the resulting systematically generated data sets provide valuable training resources for emerging artificial intelligence models that aim to capture the relationships between molecular states, genetic backgrounds and cellular responses. Such efforts could ultimately enable predictive models of cellular behaviour, including virtual cells capable of simulating responses to previously unobserved conditions^12–14^.

Large proteomic experiments are affected by batch effects that result from samples processed in multiple batches, acquired over weeks or months, and sometimes, using multiple chromatographic columns, even MS instruments. If left uncorrected, these technical effects can be easily mistaken for biological signals, and if systematic, are easily learned by machine learning algorithms and confound their performance^15–17^. In order to minimise the impact of these technical factors, the community has developed i) increasingly automated sample preparation workflows^18–20^ and internal analytical standards (such as OSPP)^21^ that are better scalable and provide more robust results across platforms, ii) data-independent acquisition (DIA) strategies that minimise the stochastic elements of proteomic data acquisition,^22^ and iii) software such as DIA-NN^3^ or Spectronaut^4^, that are able to handle large experimental data sets and include rigorous quality control at the step of raw data processing. Equally important steps are the data transformations that remove the remaining technical effects post raw data processing, collectively known as proteomic data preprocessing^16,23^. Indeed, proteomic data preprocessing is often a bottleneck, as it can be severely time consuming and may require expert knowledge. In order to simplify preprocessing, several computational tools and pipelines have been developed. These cover normalisation, imputation and quality reporting for the proteomic end users and support the identification and quantification of differential protein expression^24–28^ (Supplementary Table 1). However, much remains to be done to satisfy the need of making proteomic data sets optimal for the next generation of biological data science. First, currently, preprocessing is not standardised, often incompletely documented in the literature, and preprocessing scripts and strategies are often not deposited alongside the actual data sets. As a consequence, the proteomic data sets are often difficult to reproduce from the underlying raw data. Second, specifically large proteomic data sets can be sparse and heterogeneous, and simultaneously contain a data structure caused by drifting sensitivity, batch structure, sample-preparation differences and abundance-dependent detection limits, requiring advanced yet flexible preprocessing strategies.

At the same time, large proteomic data sets also offer thus far underexplored opportunities for data processing. For example, the larger sample size allows for the conduction of a biologically informed treatment of missing values, accounting for the distinct mechanisms of missingness in bottom-up proteomics.

In order to address these challenges, we have developed PrePAIReD, a comprehensive software suite for the preprocessing of proteomic data sets. Despite our focus on ease of use, the software is aimed for the advanced proteomic user, and allows choosing between - and evaluating the performance of - commonly used and several novel algorithms at different steps of the workflow. The software aims to make the preprocessing efficient, interactive and fully documented. To achieve this PrePAIReD combines (i) an arbitrary-order, re-enterable chain of preprocessing functionalities (later referred to as modules), which can be tuned by the user, (ii) per-value provenance of measured, filtered and imputed values, (iii) parameter recording with pre-fly validation before execution, (iv) automatic per-module visual quality assessment and reporting, (v) logging of executed procedures, their stats, errors and warnings, and (vi) containerised workflow execution, in a single system whose output is a transformed quantity matrix ready for downstream analysis and machine-readable documentation. In order to improve the data quality, PrePAIReD also contains several algorithmic improvements. For example, PrePAIReD includes missingness-type aware imputation, evaluated herein on different hierarchy levels. Furthermore, we introduce a novel graph-based imputation method which is specifically adapted to the characteristics of bottom-up proteomics to overcome the biases of frequently used methods like kNN or left-censored imputation. Additionally, PrePAIRed is metadata-aware to flexibly define hierarchy levels, confounding factors or biological or demographic information that should be corrected or conserved. Protein-specific missingness filtering, a modified topN summarisation and statistically assessed covariate correction also add to the versatility of the software. A detailed description of provided code, documentation and examples is highlighted in the code and data availability statement.

We illustrate the functionality of the pipeline on two test data sets. One data set was extracted from a 1,204 sample proteomic data set generated for HepG2 cells treated with 896 FDA-approved drugs. For this data set we focussed on a subset of biological replicates and quality controls to highlight the influence of the single modules on the overall in-data variability. As a second data set, we used a disease-related neat plasma proteomic longitudinally collected from 139 inpatients infected with COVID-19^29^. We use this data set to show that the biological signal is preserved after preprocessing while the interpretation of the data is even improved for some instances.

## 2. Implementation and architecture

Of note, as most methods can be applied on different hierarchical levels i.e. precursor, peptide or protein level, we will refer to this set as ID. In cases where methods are bound to certain hierarchy levels, these levels are mentioned explicitly.

### 2.1 Design

PrePAIReD uses a chain of interchangeable modules over a fixed data contract (Figure 1, Table 1). Each module performs one class of transformation (filtering on long-format data, filtering on wide-format data, normalisation, imputation, correction or summarisation), receives and returns the same set of files (with the exception of the module FILTERING_LONG as described below), and is unaware of which modules precede or follow it. Three properties follow from this and are the reason for the design.

**Figure 1:**
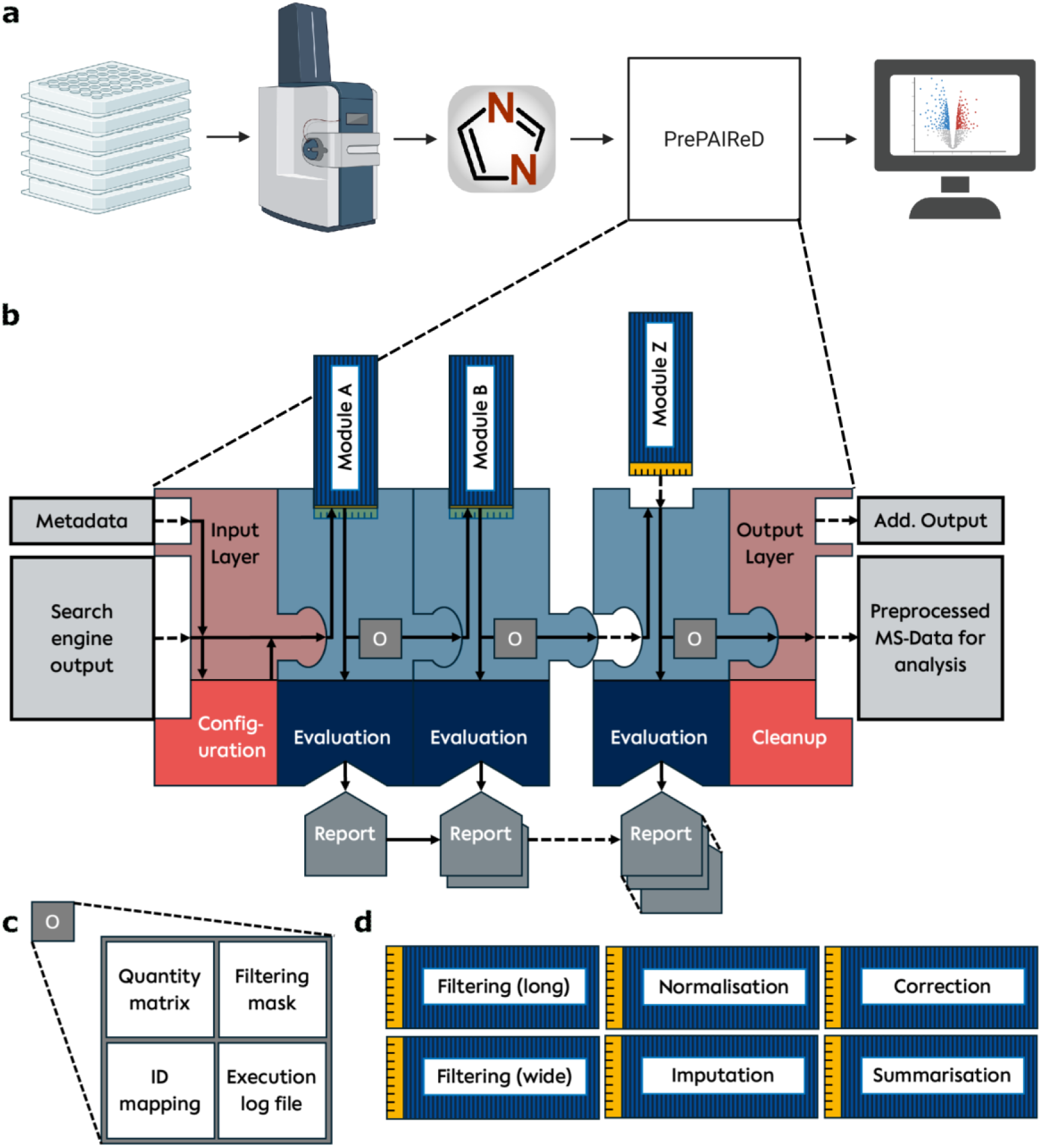
PrePAIReD, Schematic of the preprocessing workflow and implemented functionalities: (a) Depiction of an exemplary mass-spectrometry proteomic analysis highlighting where PrePAIReD is located in the process. Created in BioRender. Ralser, M. (2026) https://BioRender.com/qlrvb51. (b) General workflow design of PrePAIReD. Flow of data and different functionalities as well as input and output are highlighted. (c) Files of the data contract (Table 1) that are saved to disk, passed between the modules and updated on-the-fly. (d) Available modules. A detailed description can be found in the Modules section, the number of implemented methods per module in Table 2.

**Table 1:** Summary of the data contract.

| File | Content | Written by |
|---|---|---|
| Quantity matrix | Dense matrix, rows = IDs, columns = samples | Every module |
| Sample metadata | User-supplied table, read-only throughout | User, minimal sample metadata may be generated with provided helper function |
| ID mapping | Precursor to peptide to protein relations plus retained annotation columns | FILTERING_LONG, extended by later modules |
| Filtering mask + description | rows = IDs, columns = samples: the step and criterion of removal, or the imputation flag | FILTERING_LONG, updated by every module |
| Log file | Metrics, warnings and errors per step | Every module |

**Table 2:**
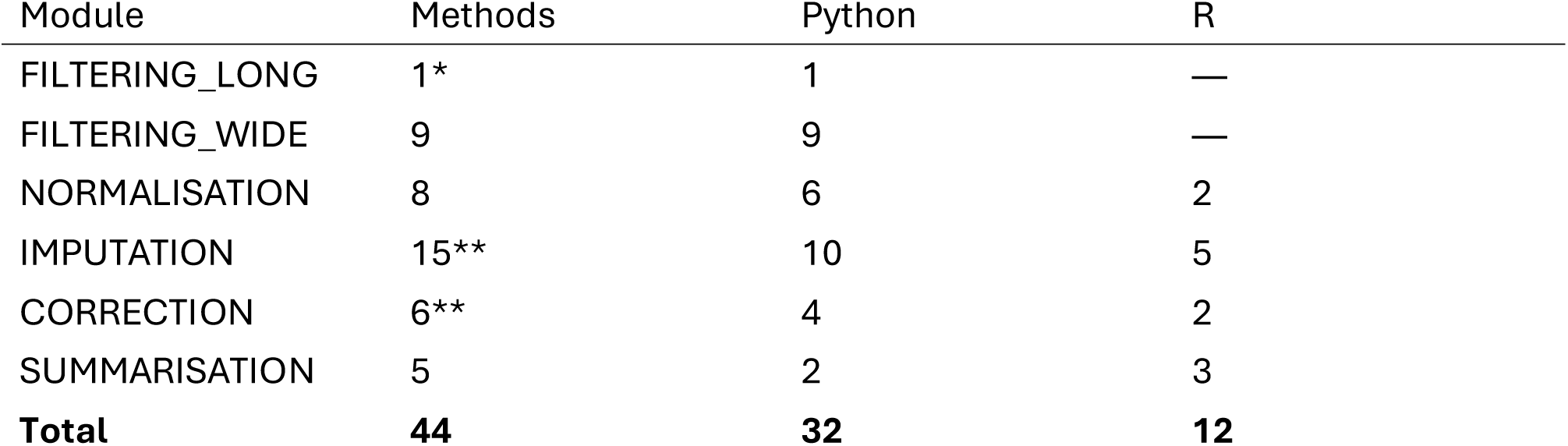
Number of distinct methods per module available for the user. *FILTERING_LONG applies static filters per sample-precursor entry and is thus counted as a collective method. **For one method each a Python and an R implementation is available which differs in the implementation and is thus counted as a distinct method for this table.

First, order is a parameter. Because no module depends on the identity of its predecessor, the processing sequence is declared in a configuration file rather than fixed in code. Second, a run can be resumed or restarted. Each step writes its complete state to disk in the same format it received. A new run can therefore start from the output of any completed step with a new parameter file to test an alternative method or threshold without repeating the steps before it. As all data are carried over at the level of the new starting point the preprocessed data remain fully traceable to the raw data. The step counter is user-set, so alternatives are written to separate directories and earlier results are preserved. Third, methods are extensible without structural change. Within each module, individual methods are dispatched by keyword. Adding a method means registering a keyword, a function with the module’s expected signature as well as the required parameters. Thus, the interface, the validation layer, the reporting layer and the evaluation module require no change. The same mechanism allows Python and R implementations of the same conceptual step to coexist: the implementation language is a property of the method, resolved automatically when the workflow is generated.

### 2.2 Data contract

A data handler in each module manages import and export of six files, which together constitute the state passed between steps (Table 1).

Only module FILTERING_LONG requires a sparse long-format search engine output and converts the data at the end of the module into this structure. From that point onward the structure is invariant. Quantities are log2-transformed as part of this conversion. As a consequence, all modules are designed to work in log-space using the explicit data format.

Metadata are never modified as they are read at each step from a preset path. Further metadata information is provided via general parameters, which also declare the sample and filename key columns, the file encoding and the sheet name in case of an Excel input. Because the contract is explicit, a matrix may be modified by the user outside PrePAIReD, and the chain can continue given the data format was not changed.

The filtering mask is the provenance mechanism. It records, for each ID in each sample whether it was detected or not, which filter removed it and highlights values that were subsequently imputed. Using this data structure it is possible to analyse why a given protein is absent from the final matrix, and which of the final values are measured rather than inferred. The latter can be used as a prerequisite for downstream modelling and interpretation.

### 2.3 Parameter generation and pre-flight validation

Configuration is a two-stage process to set up the workflow and ensure early error checks before much time or computational power is spent.

For the first stage, a graphical interface is provided to declare the module order, select a method per module, set the corresponding parameters and activate/deactivate additional settings if suitable. The interface reads the available methods and their parameters from maintained, hierarchical resource files. As a consequence, only parameters the chosen method relies on are available for the user to modify. In addition, selections are done by prefilled dropdown boxes that contain depending on the parameter either a fixed list of entries or in case of column names data read from the user’s own data and metadata. Numerical values are type sensitive, booleans are handled by checkboxes. The interface writes the parameter file and all configuration files required for an automated run to disk. Furthermore, a complete configuration can be saved to and reloaded from a human-readable file in case of later changes to the workflow. As an alternative to the interface a plain Python code with no dependencies is provided offering a more flexible and for experienced users faster way to set up a preprocessing workflow.

In the second stage, an initialisation routine checks the input files and converts the parameter file into per-module JSON and validates it. Validation covers three levels for the input data: file and column existence; identifier integrity, comprising uniqueness, absence of missing identifiers, and a strict one-to-one match between each measured sample and one metadata row. On parameter level, validation occurs as per-parameter checking of type, of membership in the allowed set for categorical parameters, and of range for numerical ones. A run that would fail in its sixth module because of a misspelled column name fails instead in the first second, with a named cause. When the workflow manager is used, initialisation is invoked automatically.

Reproducibility of stochastic methods is handled by a single base seed set in the general parameters. Each module derives its own seed as the base seed plus its step counter, so a run is exactly reproducible while two instances of the same method at different positions in the chain do not share a random state.

### 2.4 Execution modes

The same module code is reachable three ways, which differ only in how arguments are supplied. The first and recommended option is the use of the workflow manager. A Nextflow workflow executes the declared sequence inside a Docker container within a prebuilt environment. It creates the directory structure, runs the initialisation, calls each module in order, invokes the evaluation module after each step, and assembles the report. The second option is the execution of every module via command line inputs. Every module, in Python and in R, exposes the same seven-argument parser so any single preprocessing step can be executed in isolation with explicit paths. This enables easy and fast adjustments of parameters during the course of the preprocessing. As a third option Python modules can also be called within an IDE using interactive file dialogues. On top modules can be imported as packages so that every function can be applied outside of the pipeline including the evaluation module. Hence, all plotting functions of the evaluation module are designed for standalone use.

### 2.5 Logging and reporting

Module input and output is written to a log-file. The file contains the parameters used, the metrics computed as well as warnings and errors raised. Under the workflow manager this is accompanied by a per-step report section with a fixed structure: the complete parameter set passed to that module; the method applied including a short description, its implementation language and packages, and its primary reference; the diagnostic figures selected for that step including a dynamic caption; and an explicit errors-and-warnings block that states warnings and errors raised highlighted by changes in visuals. Because the full parameter set is archived, the covariates preserved and removed by a correction, the thresholds applied by a filter and the hierarchy used by an imputation are all recoverable from the report alone.

Of note, the report is written to be usable as the basis for the methods section of a study that used the pipeline or to be interpreted by large language models. The information required to reproduce a run i.e. the workflow, every method, every threshold and every package is emitted by the run itself rather than reconstructed afterwards from memory.

## 3. Modules

PrePAIReD implements 44 methods across the six processing modules (Table 2), plus helper routines that e.g. classify missingness type, construct the imputation hierarchy or add internal checks. Implemented methods were chosen to work on DIA data, which has become standard for large cohorts and exploratory studies. Methods are split between Python and R modules depending on their original implementation. Upon workflow configuration, the language is resolved from the selected method without user intervention.

### 3.1 FILTERING_LONG: identification-confidence filtering and structure creation

This module is always the first step of a new run, because it creates the files on which every subsequent module depends, performs the long-format to wide-format conversion and transforms the data to log2-space. As a consequence, it is the only module that does not accept a preprocessed wide-format quantity matrix and relies completely on the search software output. It accepts the sparse long-format output of the spectral search e.g. DIA-NN 1.8.x and 2.x^3^, in TSV or Parquet in which one row corresponds to one precursor in one sample carrying one quantity. Filtering at this stage operates mainly on the per-observation confidence metrics reported by the search engine, and is therefore the one point in the pipeline where a single value can be discarded for reasons intrinsic to its own identification rather than to its behaviour across the data set. For DIA-NN 15 preset filters are available including among others q-values at different levels, posterior error probability, proteotypicity and MS1-MS2 correlation. For output from other search engines, or for criteria not covered by the presets, arbitrary filters can be defined as parallel lists of column, operator, value and data type, which are evaluated element-wise.

The module then produces two files which are required as input for all consecutive modules: The ID mapping, relating precursor to stripped peptide sequence to protein group together with any further columns the user nominates for later use e.g. gene names or proteotypicity flags, and the filtering mask recording for each discarded ID–sample pair the filter that removed it. As FILTERING_LONG is working on static filters that are order independent, only the last applied filter that would have removed the entry is recorded for reasons of run-time and memory optimisation. In addition, a mask description that assigns each filter to a unique identifier is created. In case of labelled precursors the module can distinguish and forward this information to other modules.

### 3.2 FILTERING_WIDE: precursor-, protein-, sample-wide filtering

Compared to FILTERING_LONG, FILTERING_WIDE operates on whole precursors/peptides, proteins and samples taking into account their behaviour across the data set or prior observations e.g. regarding the quality of single samples. This distinction matters as most filters are evaluated against distributions, which might change depending on prior filters. To avoid multiple calls of the modules, filters are executed in given order within one module call.

Nine filters are implemented, acting at three levels: At sample level, samples can be excluded by arbitrary metadata criteria e.g. removal of corrupted samples or calibration samples, and by detection proportion, whose threshold can be set explicitly or estimated from the data by a parametric procedure. At precursor level, and peptide level similarly, precursors can be excluded by detection proportion, where the automatic threshold is derived non-parametrically and may be evaluated protein-wise rather than across the full matrix, by any column of the ID mapping, including proteotypicity and columns added in FILTERING_LONG, by a supplied contaminant or exclusion list, and by label substring. At protein level, proteins can be excluded depending on the number of detected peptides or precursors. The ninth method renames rather than removes precursors, aiming at harmonisation of precursor names.

Of note, completeness filtering is the step at which biologically interesting, conditionally expressed proteins are most easily lost. To avoid this, missingness estimation on protein level can recover filtered precursors by subsetting to a sample set with the protein detected, and every exclusion is retraceable by the filtering mask.

### 3.3 NORMALISATION: alignment of sample distributions

Normalisation aligns the quantity distributions of the samples so that they become comparable, counteracting e.g. differences in overall detector response or sample quality. For more robustness normalisation can be limited by consistently detected or a pre-selected list of IDs. Of note, it is advised to be used before imputation in most runs as imputation based on distance-based metrics is only meaningful once samples are on a common scale.

Eight methods are available. This includes basic mean and median centring. For median also centring on subsets is available which restricts the estimation of the normalisation factor to a defined subset of IDs and allows for filtering of samples with exceeding normalisation factors to obtain more robust data. Quantile normalisation maps ID distribution either on common distributions or on ID ranks^30^. In addition, locally weighted regression iteratively across samples, with configurable span, variant and iteration count^31,32^ or variance stabilising normalisation jointly normalising and rendering the variance approximately independent of the mean across the intensity range^33,34^ can be selected.

For this and all upcoming modules the required language is resolved on the level of the workflow manager automatically. Normalisation factors, where a method produces them, are written to disk alongside the matrix so that they can be inspected or used as a filtering criterion.

### 3.4 IMPUTATION: missingness-type-aware imputation

This module is the one that departs furthest from standard practice to ensure flexibility and depending on the research question specific imputation schemes.

Missing values in bottom-up proteomics arise from at least two distinguishable mechanisms with opposite implications: a precursor/peptide may be absent because its protein is not present in the sample, or because its abundance falls below the limit of detection in that run or is missing by other mechanisms^35,36^. Treating both with one algorithm is the default in most pipelines and is a known source of bias^35,37^.

PrePAIReD tries to distinguish for each precursor in each sample the cause of missingness. Two orthogonal classifications are available and can be combined. Protein-presence classification tests, for each protein and sample, whether any other precursor of that protein was measured, while an abundance-based classification follows the observation that detection probability in label-free proteomics is neither random nor strictly censored but varies smoothly with intensity^38^. To account for this, for each missingness-type (including combinations of presence and abundance) a separate method can be defined including no imputation e.g. if a protein is marked as missing in one sample.

On top of this, hierarchical imputation increases the flexibility of the module even more. The user can declare an ordered set of sample hierarchies e.g. plate, batch, or a collection of batches and a completeness threshold per level. With this setup, a missing value is imputed at the closest level at which sufficient observations exist first, with a fallback to the next broader level otherwise. This setup prevents smearing of technical effects like batch effects which can affect subsequent modules. The resulting imputation setup is written as a table that can be inspected, modified and reused across runs.

Fifteen imputation algorithms are implemented. Single-value replacement uses the ID minimum, mean or median. Each is also available with added variability, which avoids the artificial decrease of variance. Randomness is added either by drawing a value from a Gaussian distribution for minimum value, or in the mean and median variants by drawing from a uniform distribution with one standard deviation or one median absolute deviation in each direction respectively.

Neighbour-based imputation is available in two orientations^39^. Because the quantity matrix is held with IDs as rows, kNN passes it to the imputer unchanged and a missing value is estimated from the *k* most similar IDs, as originally described for microarray data. kNN-ML transposes the matrix first, so that neighbours are estimated among the *k* most similar samples instead, following the convention usually applied in machine learning (ML). The distinction is available as ID-wise imputation propagating the behaviour of co-eluting or co-regulated features, while sample-wise imputation propagates the behaviour of similar runs. The selected method strongly depends on whether the dominant structure in the data set is biological or technical.

Global-structure methods comprise Bayesian PCA in both Python and R implementations of the Oba algorithm^40,41^, probabilistic PCA (ppca)^41,42^, random-forest imputation via MissForest^43^, and predictive mean matching by chained equations^44^. In addition, left-censored Gaussian imputation draws from a Gaussian centred at low intensities, appropriate where missingness is known to be abundance-driven. Additionally, we implemented a novel graph-based imputation method, which is described in detail in the section Novelties.

Two behaviours are worth noting. The module skips itself when no missing values remain and the R-implemented methods currently support only the single-method use as type-specific and hierarchical imputation are only handled on Python level. For maximal transparency every imputed value and optionally the classified missingness type is flagged in the filtering mask, so the final matrix carries the information of which entries are measured and which inferred, which is rarely available in other software, but might be crucial for downstream analysis.

### 3.5 CORRECTION: removal of technical covariate effects

This module removes technical variation from the data matrix to prevent confounding effects in downstream analysis. It supports adjustment methods of both, categorical covariates like measurement batch, plate, operator or instrument and continuous covariates, such as injection order, which might occur through chromatography column degradation or detector sensitivity. Biological covariates can also be specified, either to be removed or preserved during correction.

Six correction methods are implemented. The user can fit one out of eight user-specified regression models per ID against the declared covariates and remove the fitted contribution. The model family, the covariate list and their data types, and the subset of samples used for fitting are user-defined. Models can optionally be fitted within each batch, or another sample hierarchy, to account for batch-specific technical effects. To prevent overcorrection, only features (and batches) showing a significant association with the covariate at a user-defined threshold are adjusted (see Novelties). IDs without a significant relationship to the targeted covariate remain unchanged.

Harmony minimises batch separation by iterative clustering and correction in embedding space requiring a complete matrix^45^. Limma removes batch-associated mean shifts with a linear model while retaining declared covariates of interest^32^. ComBat is available in two implementations that are deliberately not equivalent. Both estimate batch-specific location and scale parameters and shrink them by empirical Bayes, which stabilises estimation for the smaller batches^46^, but they differ in their implementation with respect to removal, preservation and subset fitting. The R implementation performs the original procedure^47^. The Python implementation additionally accepts a second covariate set, whose effects are removed and not reintroduced according to the ComBat++ extension ^48^. Nominal covariates were encoded as indicator variables prior to model fitting. As ComBat requires a complete data matrix, missing values are imputed temporarily within Python by within-sample hierarchy ID median, or with the global ID median if an ID was absent from an entire batch. Imputed values are reset to missing after correction, so the output carries the same missingness pattern as the input. To avoid unreliable batch estimates driven by imputed values, minimal precursor presence can be defined.

Of note, covariate correction can also be applied to remove biological covariates in the preprocessed data set as preparation for downstream analysis where covariates cannot be specified in a model, e.g. existing machine learning models for disease prediction.

### 3.6 SUMMARISATION: aggregation to protein level

Summarisation estimates a higher level, usually protein or peptide level from precursor quantities. It is typically the final step of the preprocessing, depending whether the downstream analysis is performed on precursor, peptide or protein level. However, most functionalities of other modules such as filtering, normalisation or imputation can also be applied on the protein quantity matrix if necessary.

Five methods are implemented. TopN summarisation estimates the protein quantity from the top *N* precursors/peptides that are most suitable for it, where suitability is a composite of three criteria: the number of measured values (values that are imputed are excluded), the abundance, and the correlation with the other precursors of the same protein. Precursors are ranked separately on each criterion, the three ranks are normalised, and their harmonic mean gives the combined score by which the top *N* are selected. The selected precursors are then combined into one value by the arithmetic, geometric or harmonic mean. Another option allows to calculate the median of aligned precursor intensities (see Novelties). Alternatively, precursors can be summed up. Of note, it is only appropriate on complete data, using a proper imputation, since the sum of a variable number of precursors is not comparable across samples.

On a more advanced level, summarisation can be done by MaxLFQ^49^ which performs maximal peptide ratio extraction using the accelerated fastMaxLFQ implementation of Pham *et al.*^50^. Medianpolish applies Tukey’s iterative row–column median subtraction^51,52^, and plm fits a robust probe-level linear model^53^.

All summarisation operates in log2 space. To avoid tracing back the base for downstream analysis, de-logarithmised matrices are additionally written to disk before and after the step.

### 3.7 Novelties

This section highlights the novelties that are implemented in the modules of PrePAIReD covering novel algorithms and their performance estimations.

#### Missingness filtering

A novelty of PrePAIReD is missingness filtering with protein-wise completeness assessment. Global missingness filters remove a precursor when it is missing in more than a set fraction of all samples. Proteins that are present in only one group of samples are therefore lost whenever that group is smaller than the required completeness, even though their absence in the other samples is informative. A typical case is an acute-phase protein such as CRP, which falls below the limit of detection in healthy individuals, so its values are missing not at random (MNAR). PrePAIReD therefore computes a precursor’s missingness only over the samples in which its protein is considered detected, i.e. in which at least a user-defined number of the protein’s precursors are quantified. On a COVID-19 plasma data set^29^, requiring two precursors per sample recovered 27 precursors of 21 proteins with a global missingness close to the 33 % threshold (35–62 %). For 13 of these proteins, all precursors would otherwise have been removed. Several of the recovered proteins track disease severity. RNASE1, CD163 and VCAM1 were detected in more samples with increasing WHO severity grade (e.g. RNASE1 in 11 % of samples at grade 0 vs 84 % at grade 7) and more often in patients who died. PF4 showed the opposite pattern. These associations agree with previous reports (CD163^56–58^, VCAM1^59^, RNASE1^60^, PF4^61^). The missingness of these proteins thus reflects concentrations below the detection limit in one patient group and would be removed by a global threshold. For other recovered proteins, detection depended on the individual or on sample handling. C4B was detected in all QC samples but in only 36 % of patient samples, with a strong patient effect, consistent with the copy-number variation of C4A/C4B^62,63^. The erythrocyte and platelet proteins PRDX2, CAT and TMSB4X depended on batch and plate, which points to pre-analytical effects such as haemolysis.

#### Imputation strategies

The graph-based imputation method introduced here exploits a structural property and key assumption of bottom-up proteomics: precursors/peptides derived from the same protein are present in a sample in a fixed stoichiometry, and their measured ratio is primarily determined by physico-chemical properties and digestion efficiency rather than by biology. That ratio should therefore be approximately constant across all samples, making imputation based on these ratios suitable for experiments with many proteins missing not at random, e.g. biological samples that were fractionated and key assumptions for other imputation strategies are violated.

For each protein group the method constructs a directed, weighted graph with nodes corresponding to precursors of that protein group and edge weights that are the median ratio between any two precursors taken across all samples in which both precursors were measured. A missing precursor is then estimated by multiplying respective estimated ratios with quantities of precursors that were observed in the same sample, and taking the median of the resulting quantity estimates. To control for rarely observed precursor ratios the quantity median can be weighted on how often two precursors are identified together in a sample and by how precise every ratio is across all samples. The method thus combines two sources of information that are usually used in isolation: global information about precursor relationships, pooled across the whole data set, and local information about the abundance of the protein in the individual sample. In this imputation method the imputed value never depends on the absolute intensities of other samples, only on their ratios, so the method does not import between-sample technical structure in the way that neighbour- and factor-based imputation can. Further the method is deliberately incomplete: a precursor whose protein has no observed precursor in a given sample or less precursors with estimated ratios to the missing one than specified will not be imputed, and is left missing rather than assigned a value with insufficient evidential basis. Another option allows the user to exclude precursors originating from peptides with variable modifications to control the impact of different peptidoforms.

Another advancement of PrePAIReD is hierarchical imputation, which allows different missingness types to be imputed with different thresholds at different technical levels such as plates, batches and super-batches (instruments, study centres,…). In addition to classifying missing values as low- or high-abundance (LA/HA), adapted from a published detection-probability model^38^, we classify a missing precursor value as protein-absent (PA) if no other precursor of its protein was detected in that sample.

To evaluate the missingness-type estimation and the subsequent missingness-type-aware hierarchical imputation, alongside classical imputation and our graph-based imputation, we designed a benchmark from the COVID-19 cohort^29^ with known values that are missing at random (MAR) or missing not at random (MNAR) with the protein observed or absent (see Methods - Creation of the imputation benchmarking set). We compared the performance of minimal imputation with noise (minval-noise), kNN (*k* = 15), missingness-type-aware imputation (kNN for HA, minval-noise for LA and/or PA values) and graph-based imputation followed by minval-noise for the remaining values (Figure 2a). In agreement with previous comparisons^35,64^ minval-noise performed best for MNAR values and kNN for MAR values (precursor-level MAE, mean of 10 seeds: MAR 0.33 vs. 2.06; MNAR, protein observed 1.22 vs. 0.95; MNAR, protein absent 3.14 vs 1.47 for kNN vs. minval-noise). Combining both according to the HA/LA estimation reduced the error (MAE 0.96 vs 1.09 for kNN), and adding the PA estimation reduced it by a further 13 % (0.83). Graph-based imputation followed by minval-noise, which needs no missingness-type estimation, halved the precursor-level error again (MAE 0.40) and outperformed all other approaches (Pearson r 0.989 at precursor level and 0.995 at protein level, seed 1). The PA and HA/LA estimations are complementary (Figure 2b): compared with HA/LA, PA gave the same error for MAR values (0.33 vs. 0.34), a slightly higher one for MNAR values with the protein observed (1.22 vs. 1.10), and a much lower one for MNAR values of absent proteins (1.47 vs. 2.60). The combination of both performed best. After graph-based imputation, only values of absent proteins remain, so the PA estimation alone determines the result.

**Figure 2:**
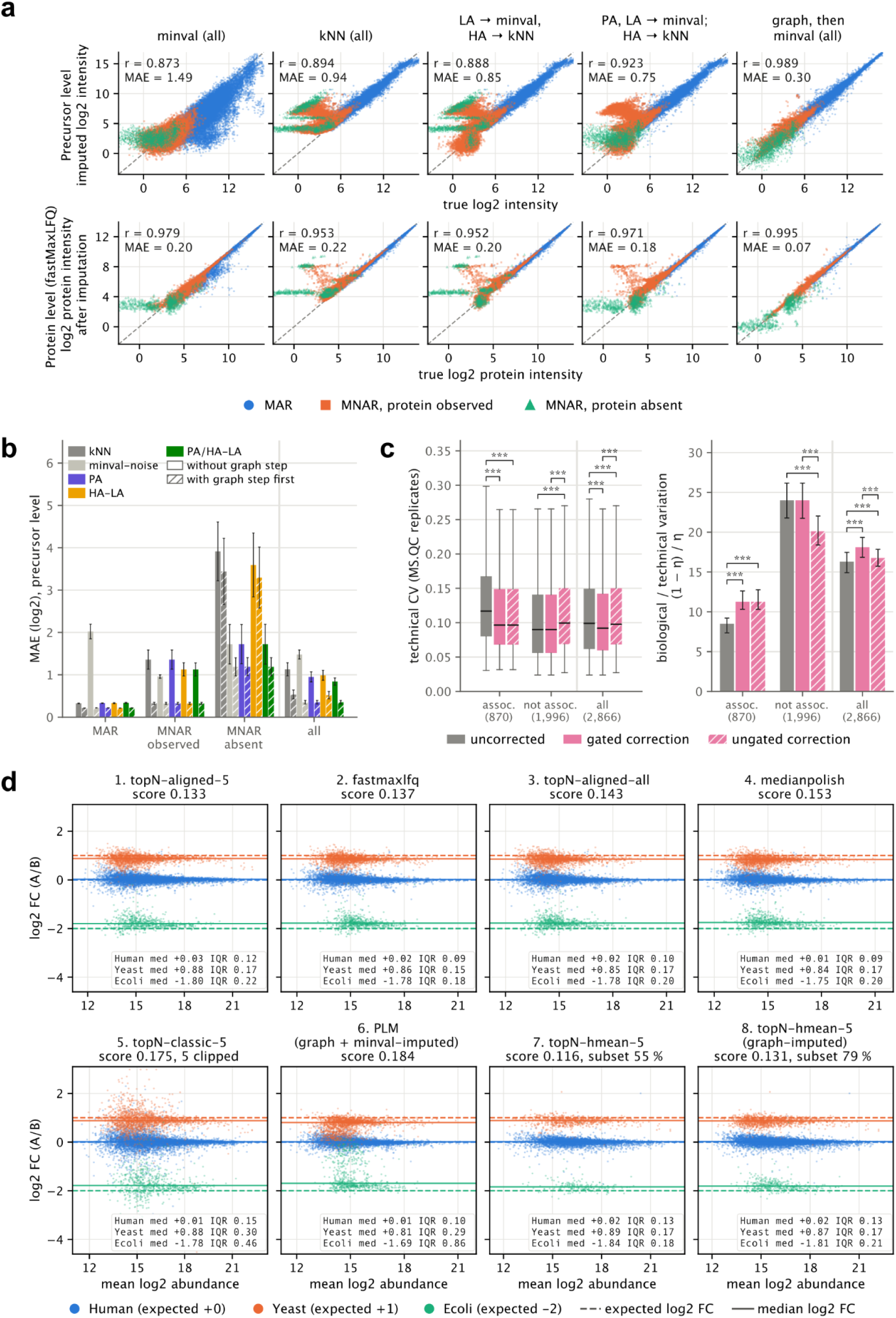
Evaluation of novel methods incorporated in PrePAIReD. (a) Imputed against true log2 intensities in one representative missingness simulation run of the imputation benchmarking set from the COVID-19 cohort (see Methods). Upper row: precursor level; lower row: protein level after fastMaxLFQ summarisation, corrected for a per-protein offset. Columns from left to right: minval-noise for all missing values; kNN (k=15) for all missing values; low-abundance (LA) precursors → minval-noise, high-abundance (HA) → kNN; protein absent in the sample (PA) or LA → minval-noise, otherwise kNN; graph-based imputation, then minval-noise for the remaining values. Colours give the true class of each missing value: MAR; MNAR with other precursors of the protein still observed in that sample; MNAR with the protein absent. Dashed line: identity. Each panel shows Pearson r and the mean absolute error (MAE). (b) Precursor-level MAE by true missingness class and over all missing values (mean ± SD over 10 simulation runs) for kNN, minval-noise and the three missingness-dependent strategies as in (a) (PA, HA-LA, PA/HA-LA). Solid bars: without graph step; hatched bars: graph-based imputation first. (c) Correction for injection order in MS batch 2 with LOESS of the COVID-19 cohort. Precursors are grouped by the significance gate (Pearson correlation with injection order, p < 0.05). Gated correction adjusts only significantly associated precursors; ungated correction as reference adjusts all. Left: technical CV of the MS QC replicates per precursor (box: interquartile range; whiskers: 1.5 × IQR; outliers not shown). Right: median ratio of biological to technical variation, (1 − η)/η with η = CV²(MS QC)/CV²(patients), with bootstrap 95 % confidence intervals. CVs are log-normal CVs of log2 data. Asterisks: paired Wilcoxon signed-rank tests over precursors, Benjamini–Hochberg corrected (*** q < 0.001). (d) Protein log2 fold change (A/B) against log2 abundance for the ProteoBench three-species benchmark analysed with DIA-NN 2.5.0 without MBR; 3 × condition A vs 3 × condition B (PRIDE accession PXD062685^54^); expected log2 FC: human 0, yeast +1, E. coli −2). Shown are the 9,115 reference proteins quantified by all methods without imputation. Dashed lines: expected fold change; solid lines: median fold change. Methods compared: topN with aligned pooling of the top 5 (1) or all precursors (4), fastMaxLFQ (2), median polish (3); classic top 5 (the 5 most intense precursors per sample^55^) (5), PLM after graph-based + minval-noise imputation (as PLM requires complete data) (6), harmonic-mean top 5 without (7) and after graph-based imputation (8). Of note, the harmonic mean yields a protein value only where all top 5 precursors are quantified, so it covers a subset of the reference proteins (percentage in the panel title). Panels are ranked by a score: the mean over species of the median absolute deviation from the expected log2 FC, after centring on the human median (lower is better). Summarisation methods covering a subset are ranked last.

#### Gated covariate correction

Drift correction removes continuous technical effects within a batch, such as the change of signal with injection order. Because the physicochemical properties of each precursor determine how its detection changes over time, not all precursors are affected equally. Other technical covariates, such as digestion efficiency (e.g. the share of missed tryptic cleavages) or the cell density of cultures at harvest, can introduce effects already during sample preparation. These effects can be removed by covariate correction, of which drift correction is the special case for injection order. Common correction methods fit a model but correct every ID (precursor, peptide or protein) regardless of whether it is affected ^17,65,66^. The closest approach, batchCorr, keeps a correction only for clusters of IDs in which it improves the quality control (QC) samples^67^. PrePAIReD introduces a covariate correction with a selectable model. It handles several covariates at once in linear models, or one after another in non-linear models such as LOESS. Before correction, it tests each ID for an association with the covariate, using a test suited to the covariate’s data type (nominal, ordinal or continuous), and corrects only the IDs with a significant association. We tested it on batch 2 of the preprocessed COVID-19 cohort (see Methods - Gated covariate correction, as batch 2 was the only batch with stratified QC samples over the measurement), only 30 % of the precursors (870 of 2,866) were associated with injection order (Figure 2c). For these precursors, gated (with significance testing) and ungated (without significance testing) correction gave identical results and reduced the technical CV of the QC replicates (median 0.117 to 0.096). For the precursors without an association, ungated correction changed the values by 0.10 log2 on average. It thereby increased their technical CV (0.090 to 0.099) and lowered the ratio of biological to technical variation (24.0 to 20.1), whereas gated correction left them unchanged. Over all precursors, gated correction therefore improved the variation ratio more than ungated correction (16.3 to 18.1 vs. 16.8). The gate also limits the damage if an unsuitable covariate is chosen: correcting for the number of identified precursors lowered the variation ratio less with the gate than without it (6.95 to 5.02 vs. 4.37).

#### Modified topN summarisation

Protein quantities are commonly summarised from their precursors either with ratio-based methods such as MaxLFQ^49^, its fast implementation in iq^50^ and directLFQ^68^, with model-based methods such as median polish^51,52^, or by averaging the N most intense precursors per sample (classic topN;^55^). Classic topN selects the precursors anew in every sample, so the precursors that make up a protein’s quantity can change between samples. PrePAIReD’s modified topN approach instead selects the *N* precursors once per protein across all samples. Each precursor is ranked by three criteria: its abundance, its correlation with the other precursors of the protein, and its completeness. The ranks are combined in a weighted harmonic mean, so that a precursor has to perform well in all criteria to be selected. All three criteria are calculated from measured values only, using the provenance mask that tracks every filtered and imputed value through the pipeline. The selection is therefore independent of the imputation. In the COVID-19 cohort, a selection that included imputed values chose a different set of precursors for 65 of 187 proteins depending on the imputation method, whereas the measured-value selection chose the same set in every case. The selected precursors are combined by an interchangeable pooling function. The default, aligned pooling, shifts each selected precursor by its median pairwise log ratio to the other selected precursors, as in MaxLFQ, and takes the median of the shifted precursors observed in each sample. It thus tolerates missing values without imputation, and the protein profile does not change when one precursor is exchanged for another in the selection. We benchmarked the performance of various summarisation methods on the ProteoBench DIA-PASEF data set (PXD062685)^54^ preprocessed only with Filtering_long (default settings without filtering by PEP) and graph-based imputation combined with minval-noise imputation for methods which required complete data. Aligned top-5 quantified the expected fold changes of the three species as accurately as fastMaxLFQ (score 0.133 vs. 0.137, mean over species of the median absolute deviation from the expected log2 fold change; 9,115 proteins) and more accurately than median polish (0.153) and classic top-5 (0.175) (Figure 2d). Its run time was in the same range as fastMaxLFQ (5.7 vs. 3.4 s) for the ProteoBench data set of 6 samples, half that of median polish. Since the precursor alignment uses ratios between precursors within the same sample rather than ratios between samples, the computational cost of aligned topN grows linearly with the number of samples *n* (O(p²·n) per protein with *p* precursors), like directLFQ^68^, whereas MaxLFQ computes ratios between all pairs of samples and solves a system with *n* unknowns per protein, so its cost grows at least quadratically with *n*^49^. Because the pooling function can be exchanged, the same selection also serves other data types. With harmonic-mean pooling, a protein is quantified only in samples where all its selected precursors were detected, so its value follows the weakest precursor. This is unsuitable for comparing protein levels between samples: on the benchmark, harmonic-mean pooling quantified only 55 % of the proteins without imputation and 79 % with graph-based imputation. It does suit elution or fraction profiles, however (e.g. size-exclusion or density-gradient fractionation, co-fractionation experiments), where the presence of a protein in a fraction matters more than its absolute level. There, requiring co-detection of the selected, mutually correlated precursors suppresses single-precursor interferences and carry-over between fractions.

### 3.8 Automated quality assessment

The evaluation module is a library of fourteen diagnostic plot types that is invoked automatically after every processing step when the workflow manager is used, and can equally be called manually or imported. Each module/method comprises a distinct set of figures that are generated automatically. All necessary information is method sensitive or extracted from the parameter file. The figures are collected in a report that also contains a dynamic caption for every figure containing information such as the colouring method or shown subsets. On top, for each consecutive module the diagnostic is performed against the pre-module quantity matrix. Additional plots that are not covered by the default setup and should be plotted and added to the report can be added via an evaluation configuration file.

Fourteen plot types are available, thirteen of which belong to the automated set (Table 3). A sample subset can be specified for most plots, for example highlighting only technical samples or split technical and biological samples.

**Table 3:** List of all figures included in the evaluation module. *Three distinct figures are generated. **Not automatically included in the report.

| ID | Title in report | Shows |
|---|---|---|
| F01 | Overall quality | Identification count and log2 quantity distribution per sample |
| F02 | Number of Filtered IDs | Unique IDs dropped per filter |
| F03 | Coefficient of variation (CV) | CV distributions compared between sample groups |
| F04* | Principal component analysis | Projected data, coloured by either a metadata column or a calculated property. Includes correlation with metadata. |
| F05 | Distribution of intensities | Per-sample quantity distribution |
| F06 | Dependency on covariate | Effect of individual features with respect to a covariate |
| F07 | Decision boundary estimation | The fitted detection boundary separating abundance-based missingness |
| F08 | Correlation of covariate | Distribution of feature-covariate correlations compared to a random distribution |
| F09 | Normalisation factor distribution | Normalisation factor distribution across samples |
| F10 | Abundance versus completeness | Hexagonal-binned plot with marginal distributions |
| F11 | Overall completeness | Completeness heatmap |
| F12** | Level of imputation | Degree of imputation with respect to missingness-type |

Imported as a library, every function accepts arbitrary subsetting of data and metadata. Furthermore, more parameters are modifiable such as colour schemes, figure size or even advanced options, which are set to default values for automatic figure and report generation.

Publication-ready example outcomes using this module are highlighted in Figure 3. Figure 3a shows the precursors after FILTERING_LONG (F01), while Figure 3b displays the completeness distribution (F10) that can be used by FILTERING_WIDE. Figure 3c highlights the alignment of distributions in NORMALISATION (F05) and Figure 3d the data provenance of both filtering modules and IMPUTATION (F02) as well as Figure 3e+f the removal of drift and batch effects using the functions implemented in CORRECTION (F06 and F04).

**Figure 3:**
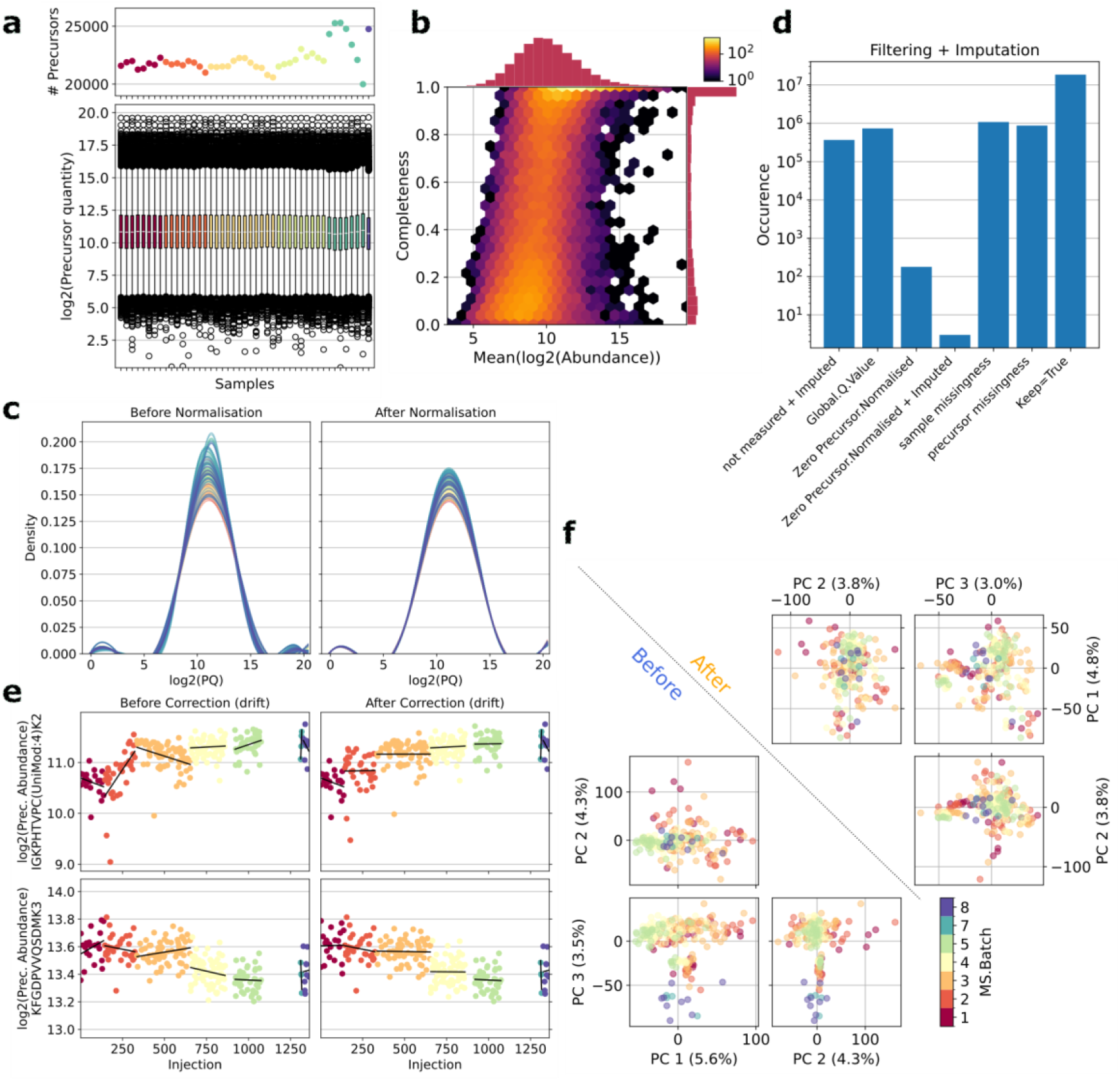
Highlight of the data transformation of selected modules: In panels (a), (e) and (f) data are coloured according to the measurement batch. Shown data are extracted from a COVID-19 data set as described below and preprocessed as described in the section Use cases (Exception: for visual purposes quantile normalisation is highlighted in figure c). (a) Number of measured precursors (top) and box plot of the precursor quantity distribution (median, first and third quartile, whiskers in maximal 1.5*interquartile distance). Outliers are highlighted as well. (b) Hexagonal bin plot of precursor abundance and precursor completeness with respective distributions projected onto one of the two properties. (c) Smoothed intensity distributions before and after normalisation. (d) Number of precursors dropped due to filtering or imputed after filtering, extracted from the filtering mask. (e) Dependency of the precursor abundance with respect to the injection order before and after batch-wise drift correction. As an example, the two precursors with highest Pearson correlation before drift correction are shown. Black lines represent linear regression to highlight change in dependency on injection order. (f) Principal component analysis before and after correction for batch effect. All precursor quantities shown in log2-space.

### 3.9 Software

Matrix operations and tabular data handling use *NumPy*^69^ and *pandas*^70^. Statistical calculations and optimisation rely on *SciPy*^71^ and *statsmodels*^72^. The neighbour-based imputation and quantile-normalisation methods use *scikit-learn*^73^. For the Python modules, Bayesian PCA uses bPCAfill, Harmony correction *harmony-pytorch*, and ComBat correction *pycombat*. R-implemented methods use *limma*^32^ for cyclic loess and linear-model correction, *vsn* for variance-stabilized normalisation^33,34^ and *sva*^47^ for ComBat. For the imputation module *pcaMethods*^41^ for Bayesian and probabilistic PCA, *missForest*^43^ and *mice*^44^ are used. For summarisation fastMaxLFQ and median polish as implemented in *iq*^50^, and probe-level modelling as implemented in *preprocessCore*^53^ are available. Workflow execution uses *Nextflow*^74^ within a *Docker* container^75^. Figures are generated with *Matplotlib*^76^.

## 4. Use cases

To demonstrate the pipeline and the effect on the data quality, we evaluated the performance on two data sets.

### Preprocessing with PrePAIReD removes batch and technical effects, accounting for identical samples and biological replicates

As a first test, we aimed to illustrate the influence of the single modules onto the data quality without highlighting biological differences. The first data set comprises samples taken from a larger study of FDA approved drugs applied to cells from a HepG2 cell-line high-throughput screening composed of drug-treated samples (*n* = 896), biological replicates treated with DMSO (*n* = 252) and pooled quality control samples (*n* = 56). Sample preparation and data acquisition are described previously^78^. In short, HepG2 cells were incubated at 37°C in 96-well plates for 24h with a drug concentration of 10 µM. Tryptic digestion was performed using a Biomek i7 liquid-handling robot. Peptides were separated by analytical flow-rate reversed-phase chromatography and acquired by DIA mass spectrometry using scanning DIA/SWATH^6^ on a TripleTOF 6600 instrument (Sciex). Precursors were quantified using DIA-NN 1.8.1^3^. This procedure resulted in a total search engine output size of 18.93 GB.

The first step FILTERING_LONG removed 2.8 % of the precursors by static filtering with remaining 38,929 precursors. For comparing the influence of the preprocessing, we removed in the next step the drug-treated samples as well as corrupted samples using the FILTERING_WIDE module. The remaining samples were now either identical samples i.e. technical quality controls or biological replicates. The aim of the preprocessing was to minimise the technical effects in the identical samples while keeping the small between-sample biological variability for the replicates. In the same step, we removed low-quality samples with too high precursor missingness (26.2 % of the samples at a threshold of 50 % missingness) and precursors with exceeding missingness (44.9 % of the precursors at a threshold of 50 % missingness) over the remaining samples. The remaining data set contained 244 samples and 21,387 precursors. To align the distributions of the remaining samples, using the NORMALISATION module we applied median normalisation on 15,537 precursors measured in at least 80 % of all remaining samples. Module IMPUTATION in the next step imputed missing high-abundant precursors (365,198 quantity matrix entries) using kNN on batch-level, while low-abundant as well as precursors belonging to a protein with no other precursors measured remained missing (275,866 quantity matrix entries). In total 7.0 % of the data set was imputed, while 5.3 % was left missing. Applying the CORRECTION module two times removed in the first application batch- and precursor-wise drift effects by fitting a LOESS model on all samples, for precursors that show a significant association (p-value ≤ 25 % due to the limited number of samples per batch) to the injection order. This adjusted on average 22.7 % of the precursors per batch (31.8 % if only batches were taken into account with enough samples left for proper estimating the association). In the second application the batch effect was removed using the ComBat algorithm (pycombat by CoAxLab). In the final step SUMMARISATION, the precursors were aggregated to protein level using the fastMaxLFQ algorithm resulting in 3,444 protein groups (2,488 distinct proteins). The total decrease in coefficient of variation (CV) for quality control samples and biological replicates is shown in Figure 4a+b. As only biological replicates are analysed and thus no strong biological effect is expected i.e. a strong drop in CV in the summarisation step is observed.

**Figure 4:**
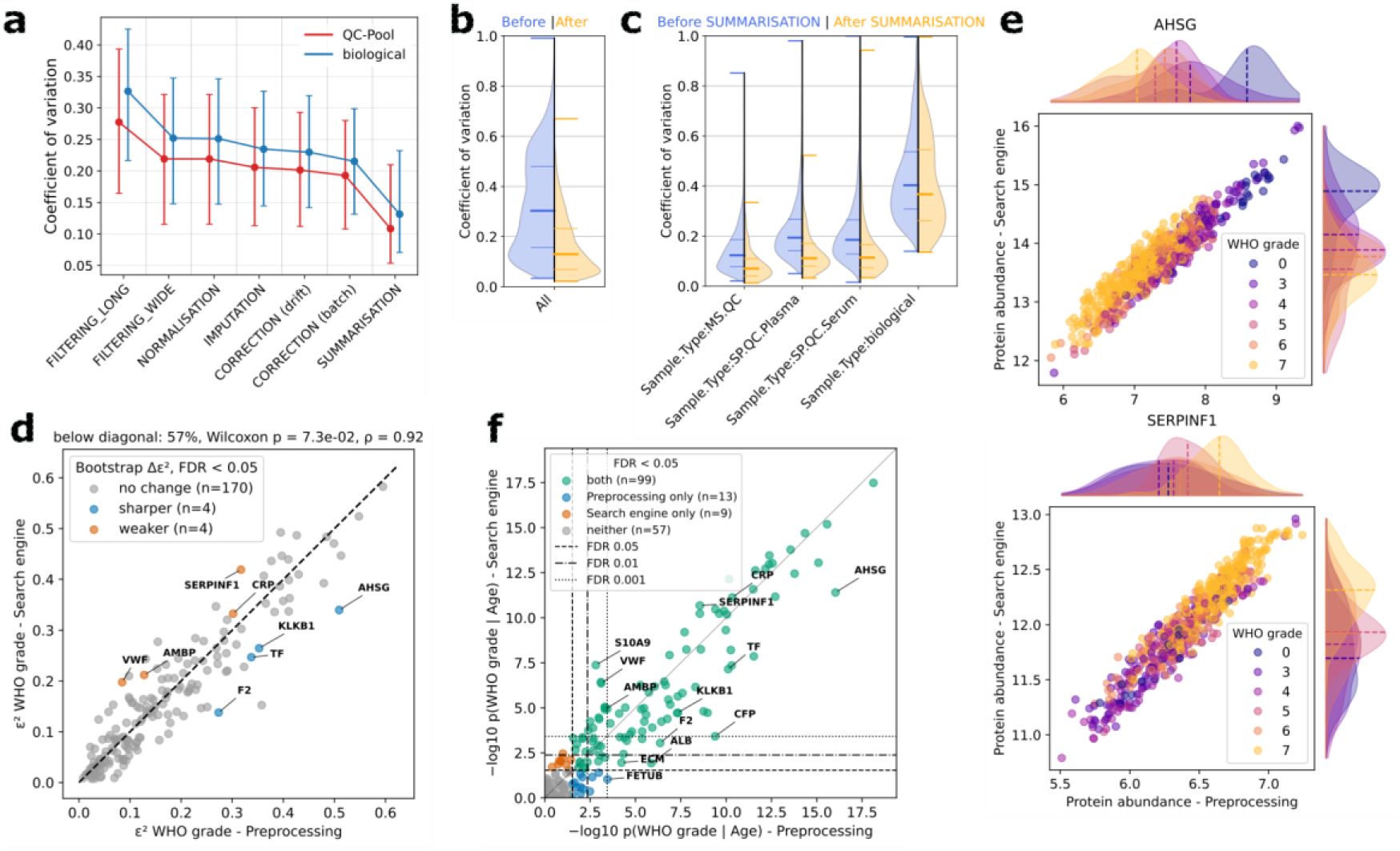
Evaluation of the performance of PrePAIReD: For the evaluation we used two data sets (a+b) a set of biological and technical replicates (test data set 1, as described below) and (c-f) a published COVID-19 data set^29^ (test data set 2) (a) Coefficient of variation (CV, adjusted to log-normal data^77^, same sample subset) after every preprocessing step for test data set 1 for the technical QC-Pool samples (red) and the biological replicates (blue). (b) CV of protein abundances directly extracted from the search engine output versus after preprocessing (minimum, first quartile, median, third quartile, maximum). Data are subsetted to the same samples/protein for comparison. (c) CV of data set 2 before (blue) and after summarisation (orange) split by sample type. Lines as in (b). (d) Rank-based effect size estimation denoting the proportion of rank variance explained by WHO severity grade. Proteins that show a significant change in effect size are highlighted. (e) Estimated protein abundance for two proteins with strong change (top: AHSG, bottom: SERPINF1) in effect size with and without preprocessing including distributions and median (dashed line) per axis separated and coloured according to WHO severity grade. (f) p-values estimated for WHO severity grade estimation using an age-aware ordinal model fitted on the search engine and the preprocessed data. False discovery rate (FDR) cutoffs of 0.05, 0.01 and 0.001 are highlighted. In addition, proteins that are only detected by one FDR < 0.05 are highlighted with different colours. Proteins with a strong change in p-value are highlighted as well.

The total run time was 1 hour 37 minutes and 51 seconds (56 minutes and 41 seconds with the removal of drug-treated samples in FILTERING_WIDE). The run was performed on an Apple M1 Chip with maximal 16 GB RAM using 1 CPU. The peak memory required was 6.8 GB (7.5 GB for the full set).

### Preprocessing of neat plasma proteomics preserves the biological signal in progressive COVID-16 disease

In a second example, we demonstrate the preservation of the biological signal while removing technical effects. For this we used a neat plasma proteome of COVID19 in patients followed up longitudinally^29^ (ID: PXD025752). The cohort covers 139 COVID-19 inpatients with in total 687 sample points, with inpatients being followed up in the median over 20 days (IQR 9–48) with up to 15 samples per patient. Peptide preparation for mass spectrometry was performed in 96-well plates, each containing 8 plasma and 4 serum sample preparation controls. After tryptic digestion, peptides were separated using analytical flow-rate reversed-phase chromatography coupled to a TripleTOF 6600 mass spectrometer (Sciex) using DIA/SWATH^6^ acquisition with a pooled quality control sample approximately every 10 runs. Precursors were quantified using DIA-NN^3^. The total data set size including technical as well as commercial plasma and serum sample preparation QC consists of 958 measured samples with a total size of the search engine output of 1.8 GB.

Static filters of PrePAIReD removed 9.71 % of the measured precursors with 4,602 precursors remaining; dynamic filtering removed 3.8 % of the samples at missingness threshold of 50 %, removed 181 precursors of proteins for which less than 3 distinct peptides were detected as described in the original publication, and consecutively 27.6 % of all precursors by a missingness threshold of 50 %; data were median normalized by 2,410 precursors measured in 80 % of all samples; drift effects were removed precursor- and batch-wise using an OLS model fitted on biological samples only due to too high differences to the commercial quality control samples which as a consequence also removed the last batch which contained only quality control samples; batch effects were removed using ComBat (pycombat by CoAxLab) fitted on the same sample set; precursors were summarized to protein level resulting in a final data set of 187 protein groups in 900 samples. No imputation was performed as some disease markers like CRP or PIGR might be inflated by imputation for less critical cases. The run time on the same setup as for data set 1 was 4 minutes 39 seconds with a maximal memory consumption of 1.5 GB.

To evaluate the performance of the run we compared the CVs of the biological samples as well as technical replicates and commercial standards before and after summarisation (Figure 4c). For technical replicates and commercial standards, we observe a strong decrease in CV as expected, while the biological samples stay nearly unchanged due to the strong molecular heterogeneity of the disease. To analyse the conservation of the biological signal further and changes due to the preprocessing, we performed several analyses. We first tested the predictability of the WHO severity grade analogous to the original paper using only the first sample per patient to circumvent effects of treatment or recovery. Predicting the exact grade on the same sample and feature space was slightly improved (Random Forest). The balanced accuracy (6 classes) increased from 0.42 ± 0.10 before to 0.53 ± 0.04 after preprocessing. As a second test we analysed the improvement in the class separation as well as the sharpness of the distributions. To estimate those two, we calculated the effect-size *ε*² denoting the proportion of rank variance explained by WHO severity grade (Figure 4d). Changes were detected in both directions, with more improvement in the direction of the preprocessed data (see diagonal Figure 4d). The general tendency stayed constant as shown by a Spearman’s *⍴* = 0.92. Significant changes were estimated using a bootstrapping approach. We analysed two significant proteins in more detail, one in each direction (Figure 4e). The separation for SERPINF1, which was not previously reported as a biomarker, decreased with preprocessing, while the distribution width increased slightly. For AHSG, which is a known biomarker^6,79^, preprocessing revealed a better separation. The signals as well as the separations are getting more defined. As a third test, we tested the significance of proteins estimating the WHO severity grade using age as a confounder. Analogous to the original publication the first time point at maximal WHO severity grade per patient was used. p-values were estimated by an ordinal model including age as a confounding factor. To ensure comparability, the analysis was performed only on samples for which a protein quantity was available. Thus, differences in p-values reflect differences in the strength of the WHO severity grade signal relative to noise in the two data sets. As for the effect size, changes in both directions are observed while the general trend stays constant (Figure 4f). This analysis is of importance as proteins are treated as significant using preset cutoffs like ɑ = 0.05, 0.01 or 0.001. In this example several proteins that are significant using the search engine output vanish if the data are preprocessed most probably due to technical effects, while others show up as significant once the technical effects are removed. This is due to the same trend as observed for the effect size estimation by obtaining better separation and sharper distributions.

In summary, preprocessing left biological signals intact and was even improved in some cases. On top, changes in p-values can change the interpretation of the data set if technical effects are not removed properly. Of note, the settings and modules used for preprocessing are of importance, as imputation of precursors that are disease state specific like precursors of CRP or PIGR can weaken the corresponding protein signal dramatically (see Novelties).

## 5. Discussion

To address the increasing need for documenting and improving the preprocessing of proteomic data sets, PrePAIReD was designed to be a reproducible, easy-to-use and flexible software for the advanced proteomic lab, to remove technical variation from bottom-up mass-spectrometric proteomic measurements. As such, PrePAIReD is used after raw data processing with software such as DIA-NN, and before the downstream use of the proteomic data for biological interpretation or model training. PrePAIReD follows three commitments: (I) Every processing step is an interchangeable module operating on the same enforced data structure connected by a universal data handler. Thus, steps can be reordered, repeated or restarted from intermediate states following a different setup. (II) Every decision is recorded i.e. parameters are saved into archived JSON, per-value filtering and imputation provenance is written to a provenance mask, method descriptions and citations as well as automated evaluation is available through a reporting system. (III) The user retains full control through parameter and configuration files generated by a dynamic graphical user interface, which are used as input for either a containerised Nextflow workflow via single-command execution or manual module-by-module execution while supported by pre-flight parameter and data validation. Together PrePAIReD functions as a tool for a broad range of proteomic applications, minimising assumptions about downstream hypothesis testing which can be performed separately using orthogonal software like amica^80^, DEP^81^, AlphaPeptStats^27^, ProStaR/DAPAR^82^, or FragPipe Analyst^83^.

The design of PrePAIReD accounts for the situation that not every data set can be preprocessed using a one-size-fits-all approach and that different data sets require specific methods applied in different orders. Indeed, depending on the experimental design, certain algorithms may be unsuitable. For example, in a cohort comprising patients with a disease and healthy controls, a lack of randomisation in the sample injection order could lead to the unintended removal of disease-associated biological effects during preprocessing. PrePAIReD’s on-the-fly reporting system enables early detection of such unintended effects. Preprocessing can then be resumed from a step preceding the one responsible for the removal of the biological signal, without rerunning the entire pipeline, while maintaining full traceability to the raw data and previous preprocessing steps, including filtering and imputation provenance.

The design of PrePAIReD makes the pipeline well suited for preparing data for machine- or deep-learning model constructions, where leakage of information between training and test data, and the overoptimistic findings that result from it, are a well-documented source of irreproducible results^84,85^. To avoid leakages, the user can split the quantity matrix on disk between any two steps and run the chain separately on each part. This permits a branched transformation in which no information crosses the boundary between training and test data. Where splitting is not desirable, hierarchical imputation provides imputing training and test data separately, if declared beforehand, as their own sets. Correction likewise enables fitting of the correction model on a subset i.e. training data and transferring the learned effect to all data. In addition, the evaluation module, which is importable independently of the pipeline, also allows a fast comparison of training and test data for homogeneity. We note that the pipeline permits this discipline rather than enforcing it, and that fold-wise processing necessarily requires one run of the chain per fold.

While PrePAIReD is mostly based on established statistical procedures, it also includes novel algorithms. We demonstrate how our protein-wise missingness filtering recovers group-specific precursors and the missingness-type aware hierarchical imputation reduces imputation artifacts. Further, our newly introduced graph-based imputation captures well the different missingness types without prior missingness type classification and outperforms other commonly used imputation strategies. PrePAIReD also contributes with advancements in drift and covariate correction by implementing gates with prior significance testing which reduce technical variation while better recovering biological variation. PrePAIReD’s new summarisation algorithm performs as good as state-of-the-art algorithms with less strict assumptions, widening its applicability for fractionated data sets.

### Current Limitations

The restarting of the pipeline from an intermediate step can save a lot of CPU-time and processing time, but this strategy requires more disk storage to save the intermediate results. Furthermore, initial filtering only covers default filters for DIA-NN output, for other search engines filters can be defined straightforwardly in the GUI and were successfully tested for FragPipe-DIA^86^, Spectronaut 21^4^ and AlphaDIA 2^87^. The type-specific and hierarchical imputation is only available for Python modules at the moment as the framework is rather complex. In this case, however, support for the R methods is planned for a future release. Every step needs to be defined by the user. Although default methods and parameters are provided, it is still up to the user to decide on a proper configuration depending on the experimental design, research question and planned downstream analysis. PrePAIReD allows for full flexibility with respect to the data set’s needs, but due to this it cannot automatically prevent misuse. This includes for example imputation of highly disease specific precursors/proteins with improper missingness filtering or the possible reduction of within-group variance in imputation if hierarchical imputation is applied incorporating biological groups. Additionally, depending on experimental design or mixing of technical effects with other effects like sample preparation, it can occur that it is not possible to separate these effects with PrePAIReD resulting in an incomplete removal of the effects with the implemented methods.

## 6. Summary

With PrePAIReD we present a dynamic software suite for proteomic data preprocessing, to be used after raw data processing, and before biological interpretation or model training. PrePAIReD provides a flexible, reproducible and systematically evaluated framework for proteomics data preprocessing, reducing technical variability while preserving biologically relevant signals. PrePAIReD covers 44 data manipulation methods distributed over six modules which can be accessed and tuned by a graphical user interface, automatic execution combining a Nextflow workflow and a Docker environment, as well as an on-the-fly parameter and data evaluation. By combining existing and novel features with quality assessment provided by an automated evaluation and reporting system, as well as transparent data provenance, PrePAIReD facilitates the generation of analysis-ready proteomics data agreeing with the FAIR principles and provides a robust foundation for downstream statistical analysis and machine-learning applications.

## 7. Code and data availability

PrePAIReD is available at https://github.com/Ralser-lab/PrePAIReD under the MIT license. The Docker image used for all analyses is distributed through the GitHub Container Registry as ghcr.io/ralser-lab/preprocessing:1.0 and is built from the Dockerfile in the repository. The user manual, covering installation, configuration and every module parameter, is available at https://github.com/Ralser-lab/Preprocessing/blob/main/docs/Manual_PrePAIReD.pdf and included in the repository. Further, we provide detailed documentation of all parameters, functions and dependencies as well as a detailed example of a manual modular use case.

## 8. Author contributions

O.L., B.M.Z., N.O., D.B., C.D., A.G.-P., S.B., R.S.M., V.F. and O.S were involved in planning the pipeline and setting up the initial structure. B.M.Z., S.B., V.F. and O.S. wrote the original code which was adapted for PrePAIReD. B.M.Z. developed and implemented methods as described in novelties. O.L., B.M.Z., C.D, A.G.-P., L.N., S.B. and R.S.M. harmonised the code to create the modular structure, as well as implemented error catching and reporting in the individual modules. O.L. and A.G.-P. implemented the data handling using a unified parser. O.L., N.O. and D.B. programmed the backbone for the automation with D.B. focusing on the pre-fly parameter and data validation. O.L. developed the frontend including the graphical user interface, N.O. the NextFlow-based backend of the pipeline. O.L. set up the evaluation structure while N.O. set up the reporting system. O.L. and N.O. wrote the documentation. O.L., B.M.Z., N.O., C.D. and K.B. tested and optimised the pipeline. O.L., B.M.Z. and M.R. wrote the first draft of the manuscript. All authors contributed to the final version. O.L. coordinated the project, while M.M. and M.R. provided funding for at least one author.

## 11. Acknowledgements

We acknowledge testing of the pipeline and input for optimization by Julia Münzner, Lisa Schlünz-Kahl, Wenxi Qi, Nir Cohen, Ziyue Wang, Sebastian Weber, Alexis García Avilés, Leonard Spranger and CJ Harbort.

## 13. Methods

The following section covers the methods for the section Novelties.

### Creation of the imputation benchmarking set

We selected all 617 precursors of the 66 protein groups that were quantified in all 923 samples with at least two precursors. To create low-abundance proteins, 30 % of the protein groups were shifted down in all samples by a value drawn from U(2, 5) log2, which brings them close to the detection limit. To create on/off proteins, 10 % of the protein groups were shifted down by U(2, 8) log2 in 25 % of the samples, in the range of the strongly varying proteins in the cohort. These shifted values served as ground truth. Each value was then removed with probability 1/(1 + exp(2(x − LOD_j))), where LOD_j is the 5 % quantile of the observed values in sample j (MNAR), and 5 % of the remaining values were removed at random (MAR). Precursors without any remaining value were discarded. Censored values were labelled “MNAR, protein absent” if no precursor of the protein remained in that sample and “MNAR, protein observed” otherwise. The benchmark matched the cohort in its share of missing values (11.3 vs 11.2 %) and of protein-absent cells (2.1 vs 2.6 %). In total, ten different seeds with random sampling were generated and evaluated.

### Preprocessing of the COVID-16 data set for evaluation of covariate correction

For the evaluation of the covariate correction in section 3.7 Novelties the COVID-19 data set was preprocessed with the PrePAIReD pipeline: FILTERING_LONG, FILTERING_WIDE, NORMALISATION, IMPUTATION, CORRECTION. In FILTERING_LONG we removed non-proteotypic precursors with run, global and library Q-values above 1 % and precursors that were identified in MS1 but not quantified in MS2 (filter_by_zero_values). In FILTERING_WIDE we applied filtering of samples by detection proportion with sample_missingness_thresh = 0.5, filtering of precursors by detection proportion with precursor_missingness_thresh = 0.33, proteinwise_precursor_missingness=1 and proteinwise_precursor_missingness_min_precursors = 2. The data was normalised using median scaling on precursors present in at least 80 % of the samples, as the default setting for the NORMALISATION module. Next, 89.5 % missing values of the data set were imputed with graph-based imputation (default settings) over the whole data set and remaining missing values imputed with minval-noise (default settings). For an unbiased evaluation of the correction methods, SP.QC.Serum and SP.QC.Plasma samples were removed using filter_samples_based_on_metadata from the FILTERING_WIDE module. The correction itself was applied as in two independent reruns of the module CORRECTION with correct_method = “adjust_confounders_batchwise” with the model LOESS per MS.Batch over the continuous covariate injection order and adjust_alpha = 0.05 for gated drift correction and alpha=1 for ungated drift correction. Coefficients of variation (CV), wherever mentioned in the manuscript, were calculated with adjustment to log-normal data as CV = sqrt(exp((SD x ln(2))²)-1)^77^.

### Sample selection

The upcoming sections cover the analysis of the published COVID-19 data set^29^.

As the data set consists of multiple samples per patient, only one sample per patient was used for the analysis. For effect-size estimation and severity group prediction, the first sample per patient was used, for ordinal regression the earliest sample at maximal WHO severity grade was used in agreement with the original publication. The analysis was restricted to proteins that remained after preprocessing. To obtain optimal comparability, each analysis was performed only on samples where values for both data sets as well as the corresponding metadata entry were available resulting in a constant set of samples per protein. Proteins with fewer than 20 such samples were excluded.

### Prediction of WHO severity grade

To assess changes in predictability of the WHO severity grade, we trained a random forest classifier using balanced class weights and default hyperparameters (*n_estimators* = 500, *random_state* = 42) as implemented in *scikit-learn*^73^ 1.8.0 on each data set. WHO severity grade was treated as a multiclass target. Missing values are handled internally in the used version. Performance was evaluated using a stratified 5-fold cross-validation with shuffling fixing the random state to 42 for both data sets i.e. identical training and test partitions with identical features. Performance was evaluated using balanced accuracy reported as mean ± standard deviation across the five test folds.

### Effect size of the WHO severity grade association

The strength of the association between protein abundance and WHO severity grade was quantified using the Kruskal-Wallis rank-sum test^88^ (*scipy.stats.kruskal*, including tie correction^71^) excluding WHO severity grades with a single sample. The rank-based effect size was calculated as *ε²* = *H*(*n*+1)/(*n*²−1), where *H* denotes the test statistic and *n* the number of samples^89^. Δ*ε²* denotes the change in effect size as Δ*ε²* = ε²(preprocessing) − ε²(search engine) where *ε²* was calculated on the same set of samples for each protein.

### Paired bootstrap test of the change in effect size

To estimate the uncertainty of Δε² a paired, non-parametric bootstrap with replacement (*n* patients) using *B* = 2,000 resamples (the seed was fixed to 42 for reproducibility) was performed. Each bootstrap recalculated Δ*ε²* on the same set of resampled samples for both data sets cancelling out sampling variations in the difference. Resamples in which the test could not be computed were discarded. The two-sided bootstrap p-value was computed as *p* = max(2·min(P(Δ* ≤ 0), P(Δ* ≥ 0)), 1/*B*), where *P* denotes the proportion of valid bootstrap resamples with difference Δ* fulfilling the condition. p-values were adjusted across proteins with the Benjamini-Hochberg correction^90^. FDR cutoff for sharper (Δ*ε*² > 0) or weaker (Δ*ε*² < 0) association after preprocessing was set to q < 0.05 while all others were treated as proteins with no detectable change given the bootstrap size and q-value cutoff. On top, *ε*² values were compared using a two-sided Wilcoxon signed-rank test^91^ and changes were analysed using Spearman’s rank correlation coefficient^92^ as implemented in *scipy.stats*^71^.

### Ordinal regression adjusted for age

To assess the association with WHO severity grade, we fitted an ordinal logistic regression for each protein and data set using s*tatsmodels.miscmodels.ordinal_model.OrderedModel()*^72,93^ treating age as a confounding factor. The WHO severity grade was treated as the target, while protein abundance and age were the predictors. Both predictors were z-scored within the respective analysis set. Models that failed to converge were excluded. p-values were corrected for multiple testing with the Benjamini-Hochberg correction^90^ separately for each pipeline. To obtain comparable p-values, each model was fit on the same set of samples i.e. same sample size, same covariates, same test analysing only within protein changes. For optimal comparability p-values were plotted while thresholds were defined on FDR level.

## 14 Supplementary information

**Supplementary Table 1:**
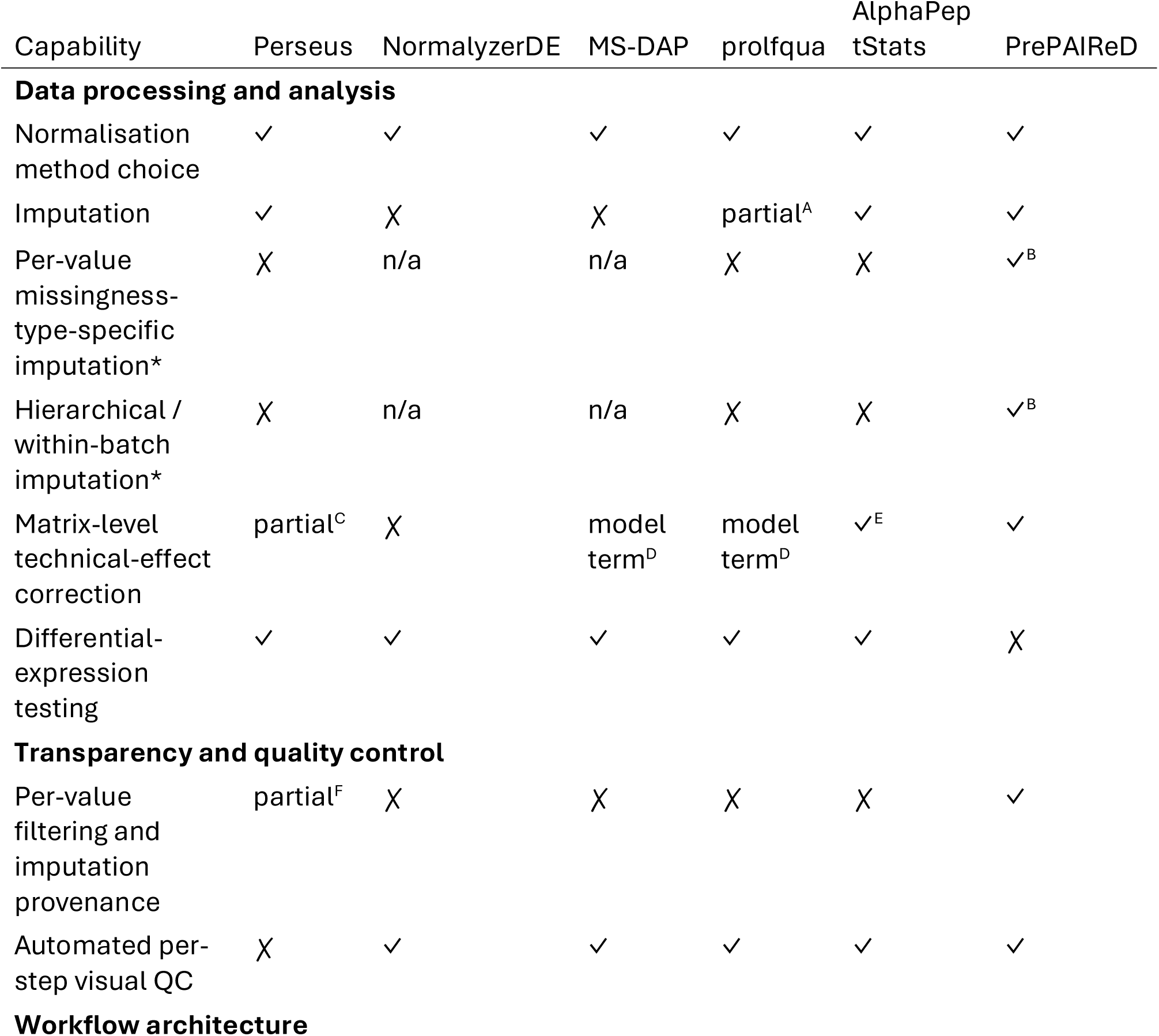
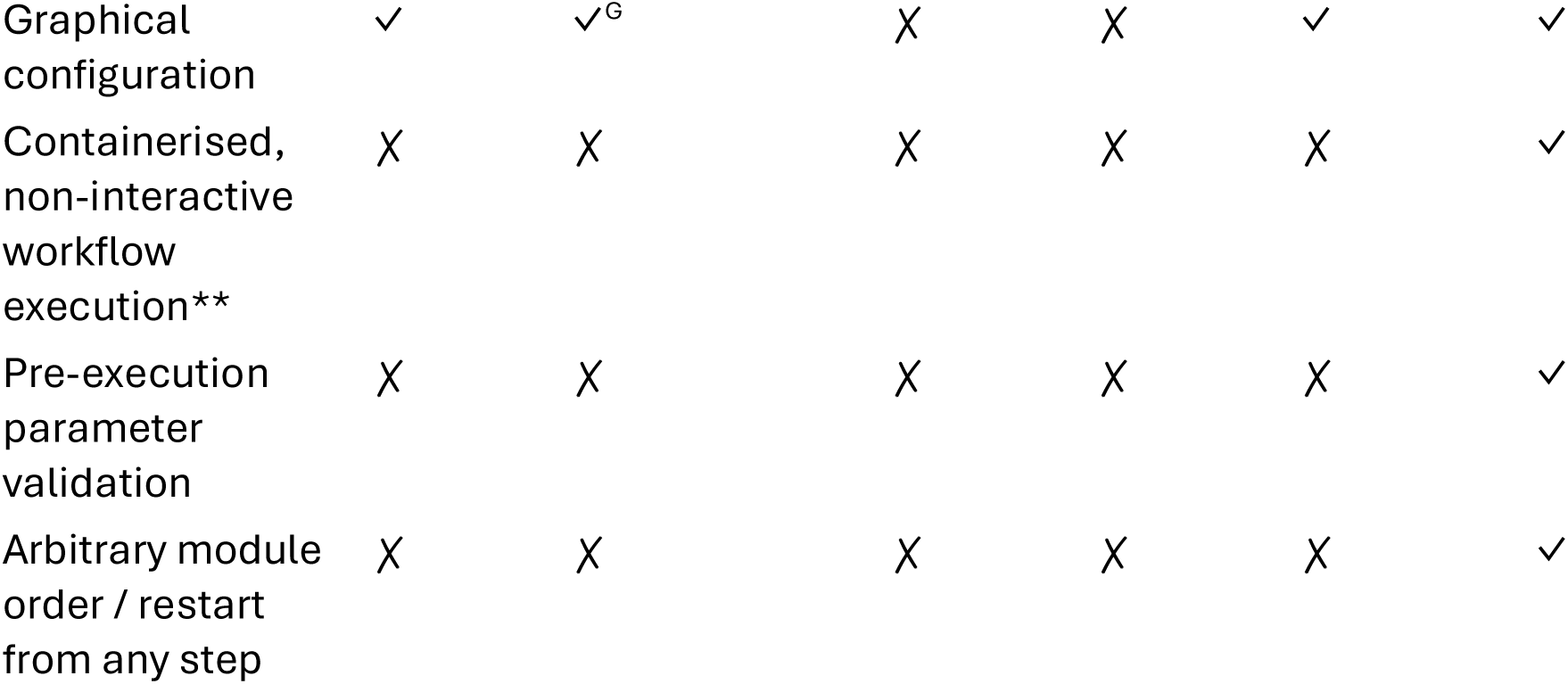
Comparison of a selection of software tools that incorporate preprocessing of the MS search-engine output. *Methods that apply a single assumed mechanism to all missing values (e.g. a down-shifted normal for left-censoring) do not qualify. **Full analysis runs end-to-end in a container under a workflow manager, driven by declarative configuration. Containers providing only an environment (MS-DAP, NormalyzerDE, AlphaPeptStats) and headless execution of a user-written script are excluded. ^A^No matrix imputation; group means substituted during contrast estimation for proteins unobserved in one condition. ^B^Only available for the Python module. ^C^Batch-wise location/scale centring only; no empirical-Bayes or latent-factor correction. ^D^Batch as a model covariate, but no corrected matrix. ^E^standalone ComBat call returning a corrected matrix; not integrated into the preprocessing workflow and requires prior imputation. ^F^Imputed values are flagged per cell and revertible; filtering provenance is limited to an optional row-level Keep/Discard flag. ^G^ Via a web server. n/a: tool performs no imputation, so the criterion does not apply.

